# Trimming antigen space for T cell receptors through conditional peptide generation

**DOI:** 10.64898/2026.12.07.771801

**Authors:** Luming Yang, Vishal Singh, Sohret M. Gokcek, Alec Calanche, Sumeyye Altunok, Munir Akkaya, Billur Akkaya, Alper Yilmaz

**Author notes:** Corresponding authors: Billur Akkaya and Alper Yilmaz. Luming Yang and Vishal Singh contributed equally. Munir Akkaya, Billur Akkaya and Alper Yilmaz jointly supervised this work.

## Abstract

Identifying the natural peptide ligands recognized by a given T-cell receptor (TCR) in its restricting major histocompatibility complex (MHC) context remains a central obstacle in adaptive immunology, autoimmune target discovery, and cancer immunotherapy. Most computational predictors adopt a discriminative classification paradigm that lacks a mechanism to propose candidate ligands de novo across a combinatorially vast peptide space; conversely, unconstrained generative sampling conflates generic peptide frequency priors with genuine receptor specificity. Here we present TRIM, a two-stage TCR-conditioned generative model paired with a dual-channel inference framework. TRIM integrates an unconditional autoregressive decoder, a pretrained protein language model, and a bidirectional interaction bridge that captures inter-chain dependencies, while incorporating HLA-binding prediction during downstream candidate filtering. Functional validation of 26 TRIM-generated candidates carrying one to five substitutions using primary HLA-A*02:01 antigen-presenting cells and NY-ESO-1-specific 1G4-*α*95:LY (c259) CD8^+^ Jurkat-MA responders confirmed cellular CD69 activation for 15 peptides, including 11 newly identified triple- and quadruple-substitution agonists. Moreover, continuous TRIM-L1 scores discriminated activating peptides above chance (AUROC 0.745, 95% CI 0.519 to 0.972 by DeLong, *P* = 0.034), outperforming TCR-conditioned baselines (EpitopeGen and evoTCR) in functional scoring. These findings establish TRIM as a calibrated, experimentally grounded antigen discovery framework for trimming peptide space de novo.

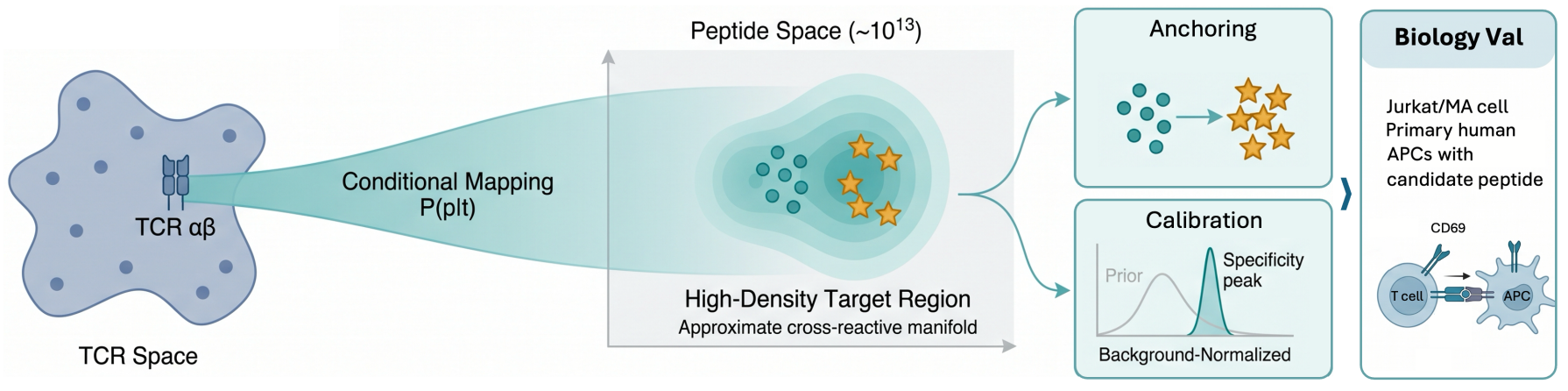

## 1 Introduction

Adaptive T-cell immunity controls intracellular pathogens, eliminates malignant cells, and preserves peripheral tolerance through molecular recognition between heterodimeric *αβ* T-cell receptors (TCRs) and peptide-major histocompatibility complex (pMHC) ligands (Pishesha et al., 2022; Rossjohn et al., 2015; Schober, 2026). In humans, MHC class I molecules (human leukocyte antigens, HLA-A, HLA-B, and HLA-C) possess a closed binding groove that canonically presents peptides of 8 to 11 amino acids to CD8^+^ T cells (Rossjohn et al., 2015; Blum et al., 2013). Each TCR chain contributes three complementarity-determining regions (CDRs), with the hypervariable CDR3 loops formed by somatic V(D)J recombination and junctional diversification typically dominating peptide contact while both chains and germline-encoded loops cooperatively establish the recognition geometry (Rossjohn et al., 2015; Quast et al., 2026; Minervina et al., 2026). Given an expanded or tissue-infiltrating TCR clone from a patient, identifying the endogenous peptides it recognizes is essential for elucidating autoimmune pathogenesis and designing personalized cancer vaccines (Pishesha et al., 2022; Schober, 2026). The same question arises for engineered T-cell therapies: because a single TCR can recognize many distinct peptides (Sewell, 2012), affinity-enhanced or otherwise engineered receptors may cross-react with unintended peptides, and mapping the peptide space a candidate receptor recognizes is therefore needed to anticipate off-target cross-reactivity (Pishesha et al., 2022; Schober, 2026).

Computational methods for antigen discovery have largely evolved along three tracks, each facing distinct bottlenecks in open-space ligand identification. First, peptide-MHC predictors such as NetMHCpan, MHCflurry, and MixMHCpred accurately model allele-specific binding and mass-spectrometry-eluted presentation (Reynisson et al., 2020; Nilsson et al., 2025; O’Donnell et al., 2020; Bassani-Sternberg et al., 2017), yet they score only the formation of the pMHC complex without modeling receptor recognition. Second, supervised discriminative TCR-peptide classifiers, spanning sequence and physicochemical interaction networks such as ERGO, NetTCR, ImRex, TITAN, ATM-TCR, and TCRoss (Springer et al., 2020; Montemurro et al., 2021; Jensen and Nielsen, 2024; Moris et al., 2021; Weber et al., 2021; Cai et al., 2022; Yang et al., 2025) as well as pretrained or multimodal encoders such as STAPLER, UnifyImmun, and UniPMT (Kwee et al., 2023; Yu et al., 2025; Zhao et al., 2025), suffer from three practical limitations: (i) public repositories such as IEDB, VDJdb, and McPAS-TCR record almost exclusively positive binding or activation events (Vita et al., 2019; Bagaev et al., 2020; Tickotsky et al., 2017), forcing discriminative training to rely on mismatched positive pairs or peripheral-blood repertoire decoys as synthetic negatives; (ii) sampling artifacts between positive and negative sources induce shortcut learning and steep performance collapse on independent or unseen-epitope benchmarks (Dens et al., 2023; Grazioli et al., 2022; Lu et al., 2026; Delaunay et al., 2025); and (iii) because the theoretical decamer space alone exceeds 20^10^ ≈ 1.02 × 10^13^ sequences, discriminative classifiers can score only pre-enumerated candidate lists and cannot proactively propose novel ligands. Third, all-atom complex structure predictors and structure-conditioned peptide designers such as TCRdock, AlphaFold 3, and HERMES capture atomic interface geometry and have demonstrated cellular activation in selected systems (Bradley, 2023; Abramson et al., 2024; Woods et al., 2026; Visani et al., 2025), yet they depend on experimental or predicted three-dimensional complex structures and incur per-complex computational costs that preclude exhaustive proteome-wide screening.

From a biological standpoint, sequence-based conditional generative modeling aligns closely with the mechanics of TCR recognition. Individual receptors exhibit broad yet selective polyspecificity: a single TCR can recognize many distinct peptides that preserve key interfacial hotspots while tolerating substantial divergence elsewhere, establishing a set-valued, multimodal, many-to-many correspondence between receptors and ligands (Sewell, 2012; Wooldridge et al., 2012; Cole et al., 2016). Directly modeling the conditional peptide distribution *P*(*p* | *t*) offers two foundational advantages. Training on positive receptor-peptide pairs eliminates reliance on synthetic negative construction during generative fitting, avoiding negative-sampling bias. At inference, autoregressive sampling traverses high-density regions of the conditional ligand landscape to propose candidate hypotheses directly from sequence space without requiring a ternary crystal structure.

Deploying a generative model for functional antigen discovery, however, requires resolving two practical pitfalls that raw sequence generation leaves unaddressed. First, conditional sequence likelihoods conflate true receptor preference with common peptide motifs and database popularity priors, causing uncalibrated sampling or raw log-likelihoods to favor frequent public epitopes regardless of the input receptor. Second, computational metrics alone do not establish whether sequence-generated candidates trigger functional T-cell activation upon presentation in a physiological HLA context, nor whether model scores capture fine-grained positional substitutions at TCR contact hotspots. Early generative frameworks such as TULIP and EpitopeGen have advanced receptor-conditioned sequence modeling (Meynard-Piganeau et al., 2024; Ma et al., 2026), yet critical gaps remain, including single-chain CDR3*β* conditioning that omits *αβ* chain cooperativity, reliance on fixed reference libraries with binary consensus voting, limited calibration against corpus-memorization confounds, and a scarcity of cellular activation benchmarks linking sequence scores to experimentally measured T-cell responses.

To address these challenges, we developed TRIM, a two-stage TCR-conditioned generative framework coupled to a dual-channel inference workflow (Fig. 1, Fig. 2). By decoupling unconditional peptide pretraining from paired-chain receptor conditioning and unifying open-space generation with likelihood-based and supervised scoring on a single backbone, TRIM enables statistically calibrated antigen discovery directly from sequence space. Below, we present the TRIM architecture and inference framework, verify cellular T-cell activation across 26 TRIM-generated NY-ESO-1 candidates in primary HLA-A*02:01 cocultures with tumor-associated antigen (TAA)-specific 1G4-*α*95:LY (c259) responders (Rapoport et al., 2015), and evaluate standardized same-distribution classification on the *Nature Methods* (NM) TCR-epitope benchmark (Lu et al., 2026).

**Figure 1:**
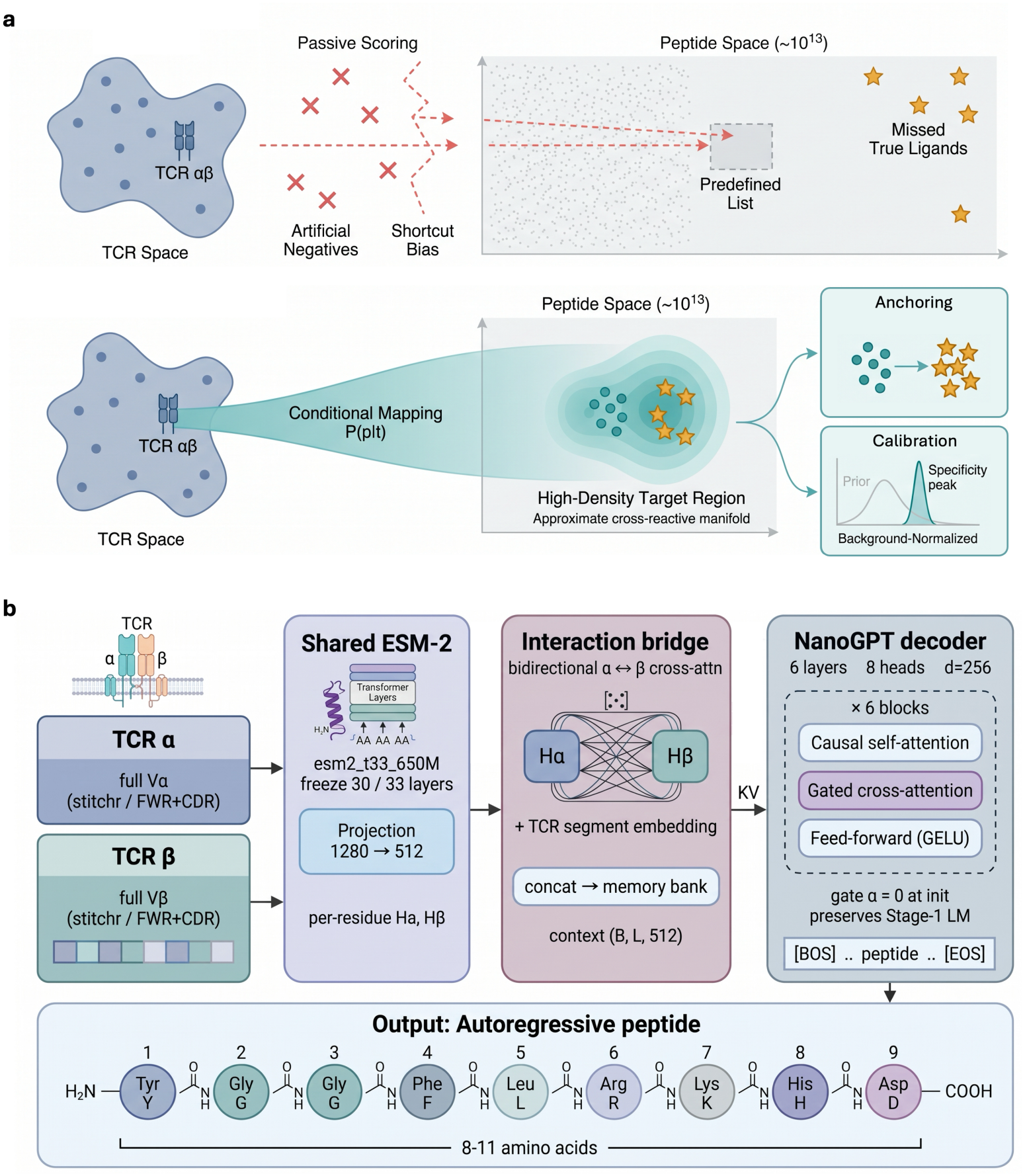
TRIM reframes antigen discovery as TCR-conditioned peptide generation. **a**, Discriminative scoring is passive: candidates are restricted to a predefined list and trained against artificial negatives, so true ligands elsewhere in the *∼*10^13^ peptide space are never examined. TRIM instead learns a conditional mapping *P*(*p* | *t*) that concentrates probability on a high-density target region approximating the cross-reactive manifold of a receptor, anchoring generation to the query TCR and reporting background-normalized specificity. **b**, Architecture. Full V*α* and V*β* sequences are encoded by a shared ESM-2 (esm2_t33_650M; lower 30 of 33 layers frozen) and projected from 1,280 to 512 dimensions. A bidirectional *α* ↔ *β* cross-attention interaction bridge, combined with TCR segment embeddings, forms a context memory bank that is supplied as keys and values to a six-layer, eight-head NanoGPT decoder (*d* = 256) with gated cross-attention; the gate is zero-initialized so that the Stage-1 peptide language model is preserved at the onset of conditioning. The decoder autoregressively emits peptides of 8–11 amino acids.

**Figure 2:**
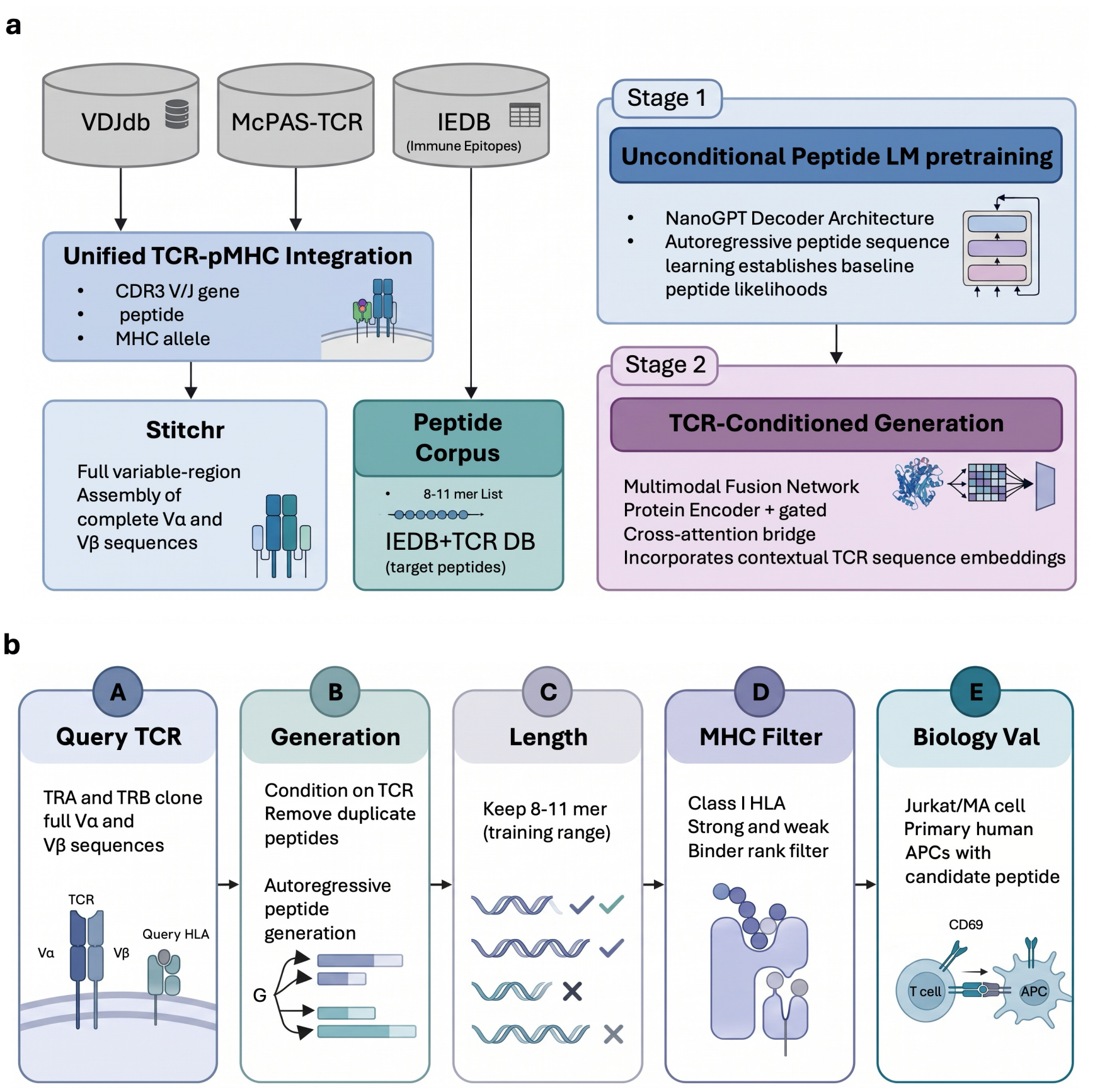
TRIM training pipeline and generation-to-validation workflow. **a**, Unified TCR-pMHC records from VDJdb, McPAS-TCR, and IEDB are combined with an 8–11-mer peptide corpus to train TRIM in two stages: unconditional NanoGPT peptide pretraining (Stage 1) followed by TCR-conditioned generation using contextual TCR embeddings (Stage 2). **b**, End-to-end discovery workflow: a query TCR (A) conditions autoregressive peptide generation (B); candidates are length-filtered to 8–11-mers (C), prioritized for class I HLA presentation downstream (D), and evaluated in cellular activation assays (E).

## 2 Results

### 2.1 Two-stage conditional generation and dual-channel inference in TRIM

To enable receptor-conditioned ligand discovery under sparse paired annotations while retaining statistical control at inference, TRIM decouples peptide language modeling from receptor conditioning across two training stages and exposes both generative sampling and direct likelihood scoring from a single trained backbone (Fig. 1, Fig. 2).

In stage one, TRIM trains an unconditional autoregressive Transformer decoder exclusively on natural 8 to 11 amino acid peptides without receptor input (Methods). Because receptor-agnostic peptide collections are broader than high-confidence paired TCR-epitope datasets, this first stage equips the decoder with a stable prior over MHC class I peptide length distributions and local amino acid syntax prior to receptor specialization.

In stage two, TRIM integrates three sequential modules to learn the conditional distribution *P*(*p* | *t*) from paired TCR-peptide records (Fig. 1; architectural and training details in Methods). First, a shared pretrained protein language model (ESM-2) encodes the input TCR*α* and TCR*β* sequences into per-residue evolutionary representations, with only the top layers fine-tuned to retain general protein priors. Second, a bidirectional cross-attention bridge exchanges residue-level information between the *α* and *β* chains and consolidates both representations into a unified receptor memory bank, while a learnable null context vector seamlessly accommodates single-chain inputs or unconditional evaluation. Third, the stage-one decoder is augmented with zero-initialized gated cross-attention layers in each block so that conditional training begins identically to the pretrained peptide language model and progressively incorporates receptor context. To counter epitope frequency skew and prevent mode collapse onto immunodominant viral epitopes, stage-two optimization combines label smoothing, output-entropy regularization, frequency-weighted sampling, and differential module learning rates.

At inference, the trained TRIM backbone supports two complementary channels tailored to distinct discovery regimes (Fig. 2). The generative channel samples candidate 8 to 11-mer peptides autoregressively from a target TCR and pairs generation with an integrated downstream HLA-filtering stage for allele-specific ligand prioritization: generated candidates are filtered for HLA presentation using NetMHCpan-4.1 (Reynisson et al., 2020) within the TRIM workflow to enforce restricting-allele specificity alongside TCR conditioning. In parallel, the scoring channel evaluates arbitrary candidate peptide panels directly via teacher-forced conditional log-likelihood log *P*(*p* | *t*), providing a training-free zero-parameter score (L0). Because common peptides naturally obtain elevated raw likelihoods across diverse receptors, TRIM normalizes each score against a reference panel of background TCRs to isolate receptor-specific gain. The same receptor-conditioned representation also supports a lightweight supervised classification head (L1) for standardized binary discrimination and candidate prioritization.

### 2.2 Functional cellular validation of TRIM-generated NY-ESO-1 agonists

A critical requirement for generative antigen discovery is verifying whether model-proposed sequences elicit functional T-cell activation following physiological HLA presentation. We therefore conditioned TRIM directly on the affinity-enhanced, TAA-specific (NY-ESO-1) 1G4-*α*95:LY (c259) TCR (Rapoport et al., 2015) and evaluated a panel of 26 TRIM-generated candidates selected for HLA-A*02:01 presentability (NetMHCpan-4.1 HLA-A*02:01 binding prediction (Reynisson et al., 2020), retaining both strong and weak binders) and by their substitutions relative to the native NY-ESO-1 epitope (Fig. 3). To assay cellular recognition directly, c259-transduced CD8^+^ Jurkat-MA (JMA) (Calogero et al., 2000; Scholten et al., 2005) responder cells (sorted to 95% surface TCR*αβ* expression with verified anti-CD3 responsiveness; Methods) were cocultured at a 1:1 ratio for 18 hours with CD3-depleted primary HLA-A*02:01-positive human PBMCs pulsed individually with each peptide at 10 *µ*M, using CD69 upregulation within the live-singlet CD8^+^CD3^+^TCR*αβ*^+^ gate as the functional readout across three independent experiments.

**Figure 3:**
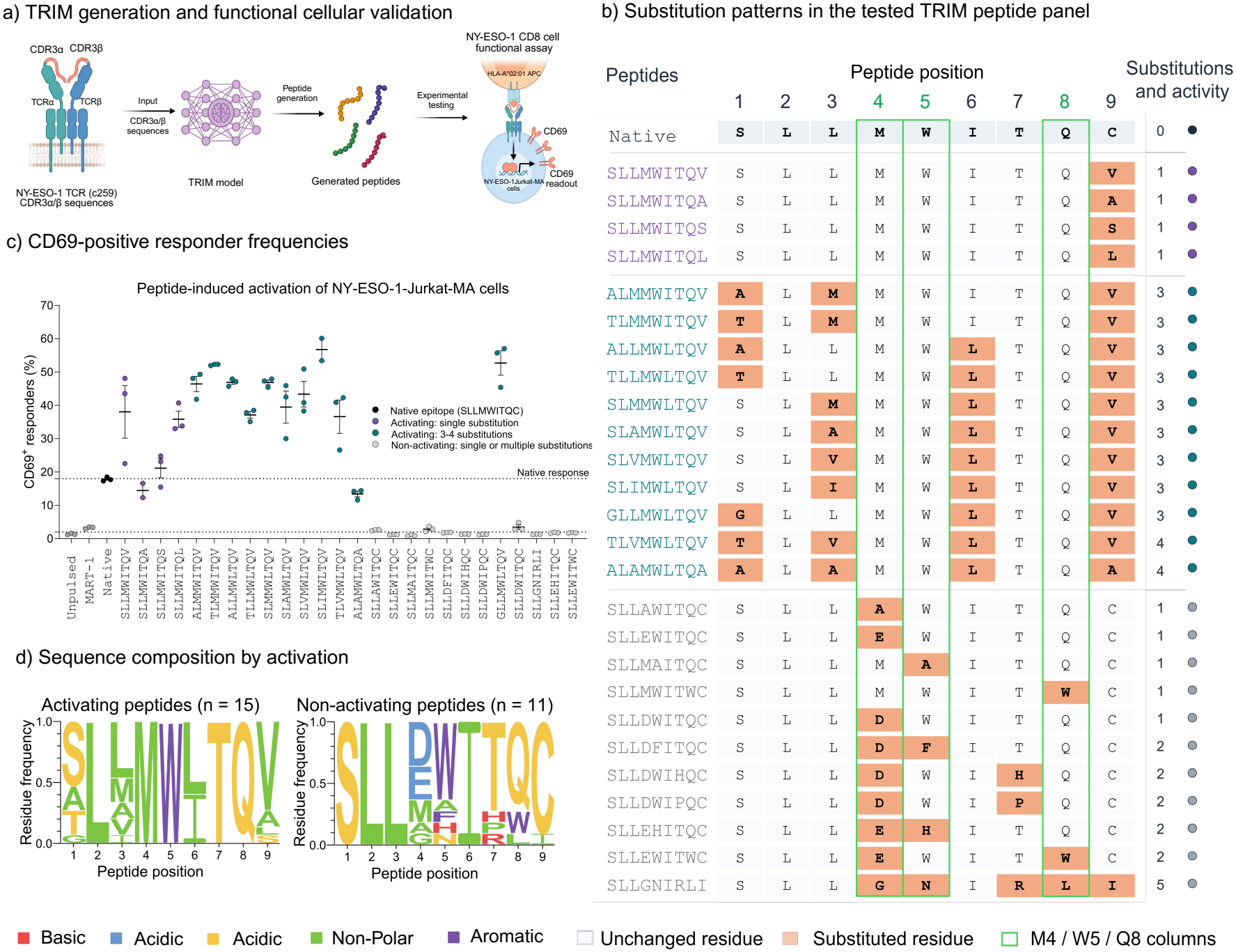
TRIM generation and functional cellular validation of NY-ESO-1 (c259) candidates. **a**, Workflow from c259 TCR*α*/*β* sequences to TRIM candidate generation and functional testing using HLA-A*02:01-positive, CD3-depleted PBMCs and c259-expressing CD8+ Jurkat-MA responders. **b**, Alignment of the 26 tested variants to native SLLMWITQC; orange cells mark substitutions, green outlines highlight positions 4, 5, and 8, and right-hand columns show substitution count and activity category. **c**, CD69+ responder frequencies after 18 h coculture with peptide-pulsed (10 *µ*M) PBMCs, alongside unpulsed, MART-1 (EAAGIGILTV), and native SLLMWITQC controls. Each dot represents one independent experiment (*n* = 3, single donor); bars show mean ± SEM. Dotted lines mark unpulsed and native responses; activation was defined as a significant increase over unpulsed controls (RM one-way ANOVA with Tukey’s post-hoc test). **d**, Residue-frequency logos (excluding native and MART-1 controls) for the 15 activating and 11 non-activating peptides, colored by physicochemical class.

The 26 tested candidates carried one to five amino acid substitutions relative to the native NY-ESO-1_157-165_ epitope `SLLMWITQC` (nine single, five double, nine triple, two quadruple, and one quintuple mutant). Their continuous TRIM-L1 binding probabilities ranged from 0.4529 to 0.6271, with 21 predicted activating and 5 predicted non-activating at the a priori operating threshold of 0.55. Leucine at position 2, a canonical HLA-A*02:01 anchor residue, was conserved across all 26 sequences. Following coculture, 15 of the 26 TRIM-generated peptides significantly activated c259-JMA cells relative to unpulsed vehicle controls (CD69^+^ responder frequencies ranging from 14% to 60%), whereas 11 peptides failed to induce activation above unpulsed or irrelevant HLA-A*02:01-binding MART-1 (`EAAGIGILTV`) control baselines (Fig. 3).

Notably, the panel included 11 TRIM-generated variants bearing three or four amino acid substitutions relative to `SLLMWITQC` (nine triple mutants: ALMMWITQV, TLMMWITQV, ALLMWLTQV, TLLMWLTQV, SLMMWLTQV, SLAMWLTQV, SLVMWLTQV, SLIMWLTQV, and `GLLMWLTQV;` two quadruple mutants: `TLVMWLTQV` and `ALAMWLTQA`). All 11 tested triple- and quadruple-substitution variants (11/11) activated c259-JMA cells, with 10 of 11 eliciting higher CD69^+^ responder frequencies than the native epitope `SLLMWITQC`. Across these 11 agonists, substitutions were restricted to positions 1, 3, 6, and 9 while preserving positions 2, 4, 5, 7, and 8. A literature survey returned no prior reports of these 11 exact sequences as c259 agonists, demonstrating that sequence-conditioned generation can discover novel, multi-substituted functional T-cell ligands without requiring three-dimensional complex structures.

Evaluating TRIM-L1 scores against experimental activation outcomes highlighted both the threshold-independent ranking utility of continuous predicted probabilities and the trade-offs inherent to fixing a single binary cutoff (Fig. 4). Threshold-independent receiver operating characteristic (ROC) analysis showed that continuous TRIM-L1 scores discriminated activating from non-activating peptides above chance across operating points, achieving an AUROC of 0.745 (95% CI 0.519 to 0.972 by DeLong, two-sided *P* = 0.034). In practice, decision thresholds can be calibrated along the ROC curve to balance sensitivity and specificity according to wet-lab screening budgets. At the a priori operating threshold of 0.55, TRIM-L1 yielded 14 true positives, 4 true negatives, 7 false positives, and 1 false negative, corresponding to an overall accuracy of 69.2% (18/26; 95% Wilson CI 50.0% to 83.5%), precision of 0.67 (14/21), high sensitivity of 0.93 (14/15), positive rank correlation (Spearman *ρ* = 0.37), and specificity of 0.36 (4/11).

**Figure 4:**
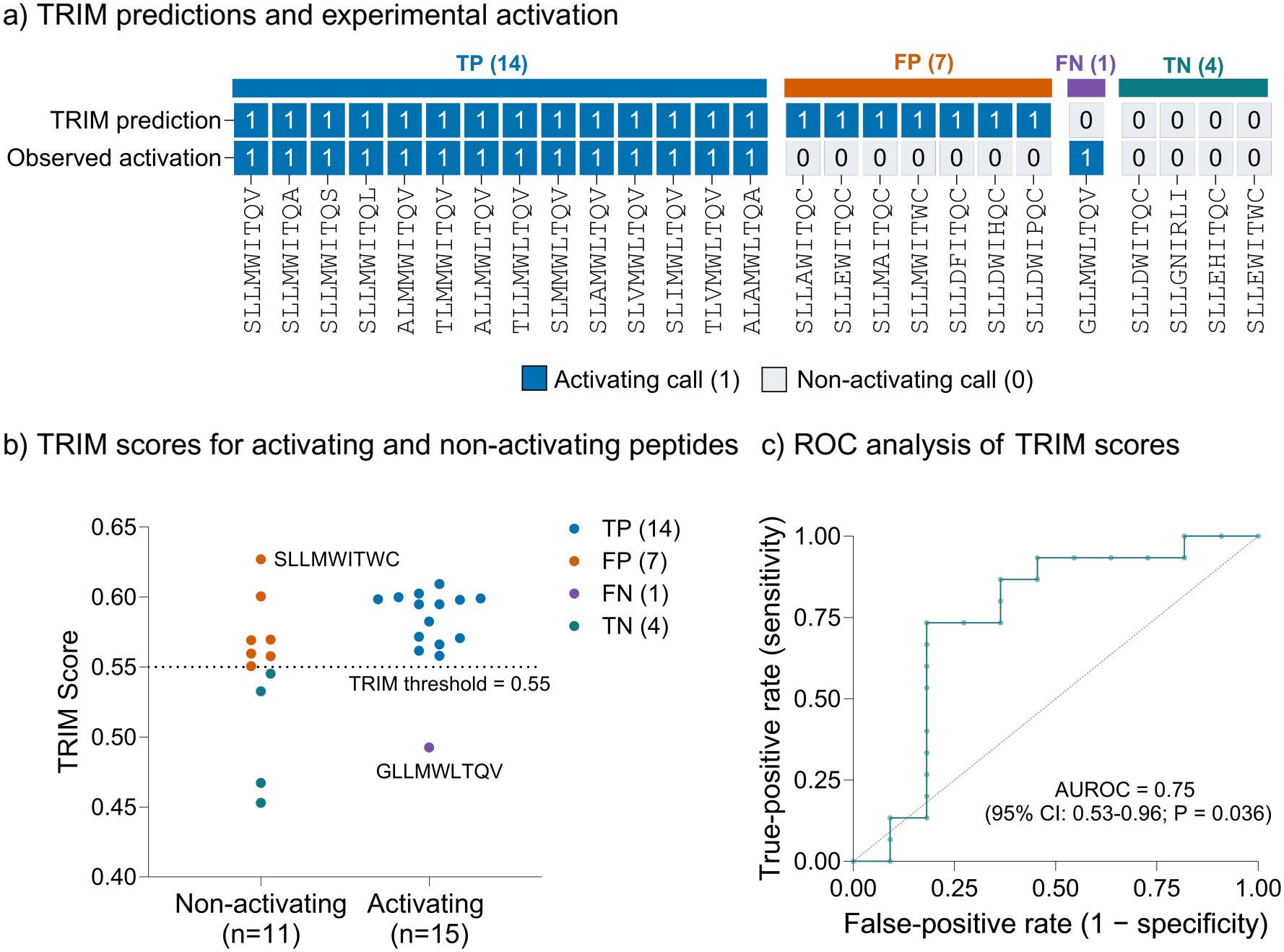
Experimental assessment of TRIM-L1 scores and binary predictions. a) Binary TRIM-L1 predictions and experimentally observed activation for the 26 tested peptides. TRIM-L1 scores at or above the prespecified threshold of 0.55 were labeled positive. Blue cells denote positive activating labels (1), and light gray cells non-activating labels (0). Classification groups comprise 14 true positives (TP), 7 false positives (FP), 1 false negative (FN) and 4 true negatives (TN). b) Continuous TRIM-L1 scores grouped by experimental activation status. Each point represents one peptide, with colors indicating TP (blue), FP (orange), FN (purple) and TN (green). The dotted line marks the 0.55 threshold value. SLLMWITWC (0.6271) and GLLMWLTQV (0.4926) identify the highest-scoring non-activating peptide and the false-negative peptide, respectively. c) Receiver operating characteristic curve calculated from the continuous scores of the 15 activating and 11 non-activating peptides. The diagonal denotes chance discrimination. AUROC = 0.75 (95% CI, 0.53–0.96; two-sided *P* = 0.036 for the null hypothesis AUROC = 0.50) as given by the GraphPad Prism ROC summary. The text reports DeLong estimates for the same scores (AUROC 0.745, 95% CI 0.519 to 0.972, two-sided *P* = 0.034); the two differ marginally because the CI and *P*-value estimators differ, while the underlying scores and ranks are identical and the AUROC differs only by rounding. Analyses used one score and one experimentally assigned activation label per peptide.

Retrospective sequence alignment of the 26 variants clarified the positional determinants underlying cellular activation in this panel. Every one of the 15 experimentally activating peptides retained native methionine at position 4 (M4), tryptophan at position 5 (W5), and glutamine at position 8 (Q8). Every one of the 11 non-activating peptides carried a substitution at one or more of these three positions. Within this 26-peptide panel, preserving M4, W5, and Q8 separated all 26 peptides cleanly (26/26). Two-position subsets misclassified peptides altered at the omitted position (25/26 for M4/W5 due to the Q8W variant `SLLMWITWC`; 21/26 for W5/Q8). All seven TRIM-L1 false positives carried substitutions at M4, W5, or Q8 (including the highest-scoring peptide `SLLMWITWC` at 0.6271). The sole false negative (`GLLMWLTQV`, score 0.4926) retained all three residues. The structural interpretation of this M4/W5/Q8 pattern is addressed in the Discussion.

### 2.3 Standardized and functional scoring benchmarks

To complement our cellular activation studies with a standardized discriminative check, we evaluated the TRIM backbone on the official five-fold NM benchmark (Lu et al., 2026) (CDR3*β*-only inputs, antigen-specific negatives at a 1:1 ratio). To prevent any train-test data leakage, TRIM was retrained strictly from scratch within each fold’s training split rather than reusing the full-corpus checkpoint. We evaluated performance on the `internal_test` split, which provides a clean same-distribution benchmark without cross-database train-test epitope overlap.

Across all compared methods on the `internal_test` split, TRIM augmented with its lightweight supervised head (L1) achieved the strongest discrimination (Fig. 5a–d). Using the standard fold-specific retrained backbone, TRIM-L1 reached a pooled AUPRC of 0.721 and a per-epitope macro AUPRC of 0.662 (pooled AUROC 0.711, macro AUROC 0.640). Initializing L1 from a longer-trained, strictly fold-isolated generative backbone further raised performance to a pooled AUPRC of 0.733 and a macro AUPRC of 0.670 (pooled AUROC 0.726, macro AUROC 0.645). Both TRIM-L1 configurations substantially exceeded the dedicated supervised baseline TCRoss (Yang et al., 2025), which reached a pooled AUPRC of 0.512, macro AUPRC of 0.552, and chance-level AUROC of 0.500 on the same split.

**Figure 5:**
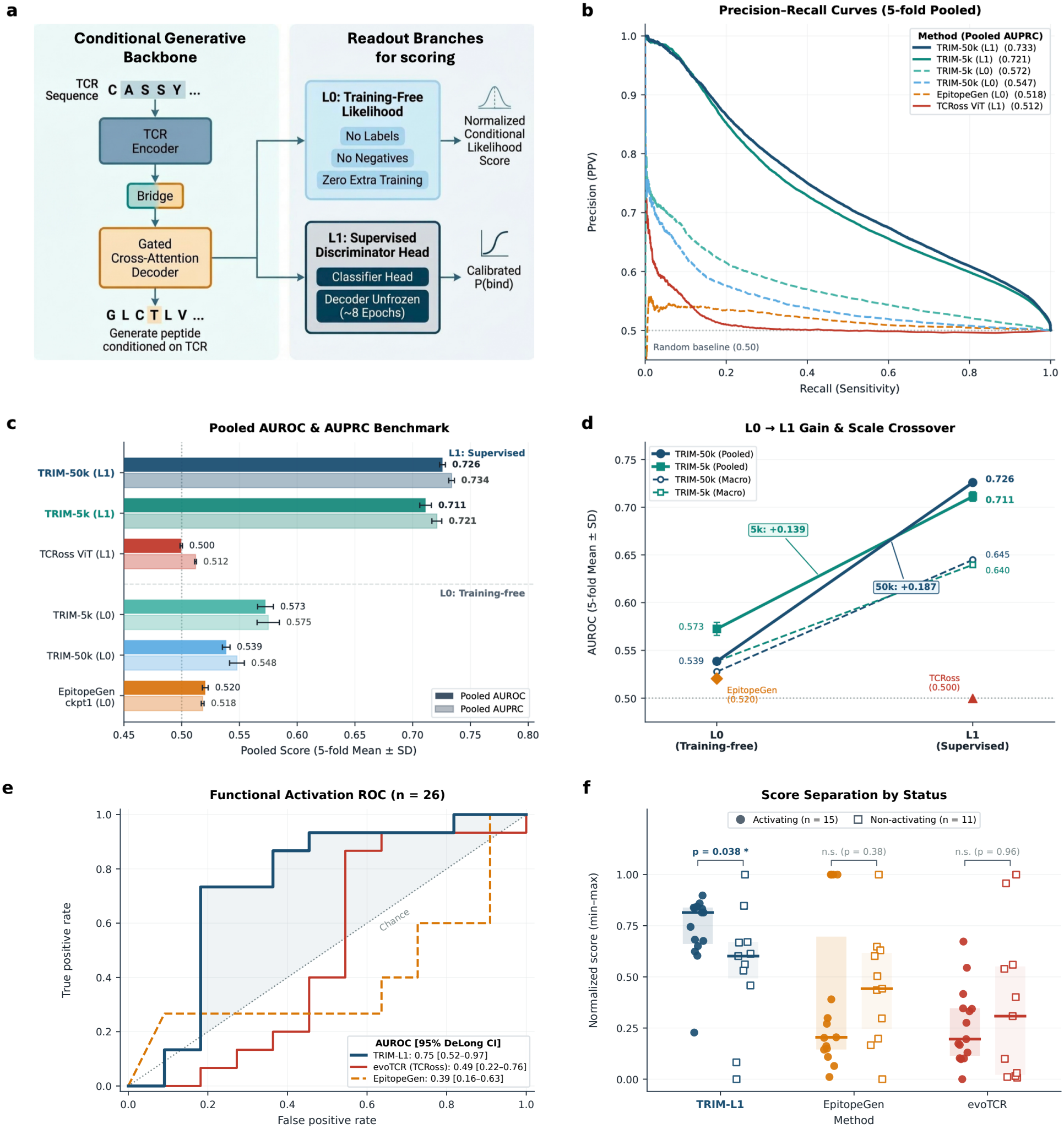
Standardized NM benchmark and functional NY-ESO-1 scoring comparisons. **a**, Conditional generative backbone and dual readout branches: training-free, background- and length-normalized conditional likelihood (L0) and a supervised discriminator head (L1; decoder unfrozen for *∼*8 epochs) outputting *P* (bind). **b**, Five-fold pooled precision–recall (PR) curves for training-free (dashed) and supervised (solid) methods (pooled AUPRC in legend; dotted line, 0.50 random baseline at a 1:1 class ratio). **c**, Per-fold AUROC (dark) and AUPRC (light) across methods (mean ± s.d., five folds). **d**, L0-to-L1 transition for TRIM-5k (+0.139) and TRIM-50k (+0.187) in pooled (solid) and per-target macro (dashed) AUROC (mean ± s.d.) relative to EpitopeGen and TCRoss. **e**, ROC curves comparing TRIM-L1, EpitopeGen, and evoTCR (TCRoss) on the 26 tested NY-ESO-1 peptides (AUROC with DeLong 95% CI). **f**, Within-method min–max normalized score distributions stratified by experimental CD69 activation status (two-sided Mann–Whitney *U* test; *, *P* < 0.05; n.s., not significant).

Comparing L1 against TRIM’s own training-free likelihood readout (L0) quantified the value of supervised calibration on top of generative representations. On `internal_test`, L0 yielded a pooled AUPRC of 0.55 to 0.57 and a macro AUPRC of 0.57 to 0.58, matching the likelihood-based generative comparator EpitopeGen (pooled AUPRC 0.52, macro AUPRC 0.57). These results confirm that TRIM’s generative backbone learns transferable receptor-peptide representations that, paired with a lightweight supervised head, outperform the dedicated supervised classifier baseline evaluated here (TCRoss) under clean same-distribution protocols.

We next evaluated whether this scoring advantage extends from database-derived benchmarks to our experimentally validated NY-ESO-1 functional panel (Fig. 5e,f). We applied two TCR-conditioned baselines, EpitopeGen (Ma et al., 2026) and evoTCR/TCRoss (Yang et al., 2025), to assign continuous scores to the 26 tested peptides using measured CD69 activation status (15 activating, 11 non-activating) as ground truth. Whereas TRIM-L1 separated activating from non-activating peptides above chance (AUROC 0.745, 95% CI 0.519 to 0.972 by DeLong, two-sided *P* = 0.034; AUPRC 0.725 against a positive baseline of 0.577; Mann–Whitney *U P* = 0.038), neither baseline performed better than chance (EpitopeGen: AUROC 0.394, 95% CI 0.158 to 0.630, *P* = 0.377, AUPRC 0.593; evoTCR/TCRoss: AUROC 0.491, 95% CI 0.224 to 0.758, *P* = 0.947, AUPRC 0.549).

## 3 Discussion

A central methodological insight of this study is the practical advantage of decoupled two-stage conditional generation for sparse immunological data. Because public paired TCR-epitope datasets cover only a tiny fraction of the theoretical peptide-MHC space and are heavily skewed toward immunodominant viral epitopes, pretraining an unconditional peptide language model on natural 8 to 11-mer ligands first establishes a well-formed prior over peptide syntax without relying on receptor annotations or synthetic negatives. Notably, because this stage-one prior is learned directly from natural MHC class I ligands, TRIM-generated peptides are substantially enriched for MHC-presentable motifs relative to unconstrained or random sequence generation and to other generative baselines, even before explicit allele filtering (although most raw outputs still require allele-specific filtering); pairing this backbone with the integrated downstream NetMHCpan-4.1 filtering stage therefore provides a modular route to enforcing restricting-allele specificity alongside receptor recognition. Smoothly injecting paired-chain receptor context in stage two yields three concrete advantages over discriminative classifiers and single-stage generators: it captures *αβ* chain cooperativity (Montemurro et al., 2021; Minervina et al., 2026), proposes multi-substituted ligands directly from sequence space without requiring three-dimensional complex structures—complementing structure-guided frameworks such as HERMES (Visani et al., 2025)—and unifies open-space generation with likelihood and supervised scoring on one shared backbone. The discovery of 11 unreported triple- and quadruple-substitution c259 agonists that preserve interfacial hotspots M4, W5, and Q8 while tolerating variation at positions 1, 3, 6, and 9 illustrates how sequence-conditioned generation navigates valid regions of a receptor’s polyspecific landscape. Among the 26 tested peptides, TRIM-L1 ranked these 11 previously unreported multi-substitution agonists with a median rank of 12 (1 = highest score), placed 7 of 11 in the top half of the ranking (rank *≤* 13), and called 10 of 11 positive at the prespecified 0.55 threshold, whereas the likelihood-based generative comparator EpitopeGen ranked them at a median of 20, with 2 of 11 in the top half. TRIM-L1 therefore placed these novel agonists substantially higher than the likelihood-based comparator, although the ranking was not uniform (the lowest, `GLLMWLTQV`, ranked 24th of 26) and this descriptive comparison rests on only 11 peptides from a single receptor panel. In the retrospective alignment of the tested panel (Results), all 15 activating peptides retained M4, W5, and Q8. Consistent with prior structural studies of parental 1G4 and mutational fingerprinting of c259 (Chen et al., 2005; Karapetyan et al., 2019), M4, W5, and Q8 occupy critical TCR contact positions; because prior studies have also identified active c259 ligands harboring M4L in alternative sequence backgrounds (such as `FLTLWLTQV`) (Karapetyan et al., 2019), this M4/W5/Q8 pattern represents a context-dependent constraint within the tested panel.

At the same time, our results and recent community audits underscore a foundational bottleneck facing the entire TCR specificity field: the quality, heterogeneity, and limited reproducibility of public TCR-pMHC training and evaluation corpora. Public repositories aggregate records derived from diverse experimental endpoints, including pMHC multimer staining, biophysical affinity measurements, pathology associations, and functional T-cell activation assays, which capture distinct biological events and carry substantial study-selection bias (Schober, 2026; Drost et al., 2025). Crucially, a landmark large-scale functional reevaluation of publicly annotated TCR-pMHC pairs under standardized conditions recently demonstrated that roughly half of previously reported pairs fail to reproduce the expected functional reactivity (Messemaker et al., 2026). That finding has profound consequences for computational modeling: when a substantial fraction of positive labels in public databases represent non-reproducible or non-functional annotations, models trained on raw aggregated tables inherit label noise that obscures sharp residue-level specificity boundaries, while benchmark scores computed on unverified test splits can systematically misestimate true predictive capability (Messemaker et al., 2026; Lu et al., 2026). Furthermore, high-frequency epitope overlap across public repositories complicates cross-database evaluation, motivating strict provenance auditing and direct experimental functional validation. In this light, experimentally verified panels of closely related activating and non-activating variants, such as the 26-peptide c259 panel characterized here, provide an essential complement to database-derived negatives by pinpointing exact positional sensitivities that inform both evaluation and model refinement. The same caveat applies to TRIM: because it is trained on these public repositories, avoiding synthetic negative sampling removes one source of bias but does not remove mismatched or non-reproducible positive pairs (Messemaker et al., 2026), so residual positive-label noise in the training corpora may still limit receptor-specific resolution. As an experimental caveat on this panel, 10 of the 11 newly identified triple- and quadruple-substitution c259 agonists incorporate the canonical C9V anchor substitution (matching the high-stability analog `SLLMWITQV`), so part of their elevated activation potency relative to wild-type `SLLMWITQC` likely reflects enhanced HLA-A*02:01 binding stability alongside preserved TCR contact geometry.

Looking ahead, extending conditional peptide generation into a routine engine for patient-specific antigen discovery will benefit from three directions: incorporating explicit HLA allele conditioning into generative pretraining, integrating complementary presentation and structural modeling for high-value candidate refinement, and coupling generative prioritization with calibrated uncertainty estimation and high-throughput functional validation (Messemaker et al., 2026) to form a closed computational-experimental loop.

## 4 Methods

### 4.1 Training corpora and receptor sequence definitions

Training data for TRIM were compiled from public TCR-epitope and peptide repositories, including VDJdb, McPAS-TCR, IEDB, and NetMHCpan-associated ligand collections (Vita et al., 2019; Bagaev et al., 2020; Tickotsky et al., 2017). The stage-one unconditional peptide language model corpus was constructed from large-scale IEDB peptide exports filtered to canonical MHC class I lengths of 8 to 11 amino acids. The stage-two conditional training corpus comprised 101,998 paired TCR-peptide records with maximum peptide length set to 11 amino acids. Standardized external classification benchmarking followed the official five-fold cross-validation splits of the NM benchmark (Lu et al., 2026), which specify CDR3*β*-only inputs and antigen-specific negative pairs at a 1:1 positive-to-negative ratio.

Across public databases and experimental reagents, two 15-residue CDR3*α* variants are associated with 1G4: the parental wild-type sequence CAVRPTSGGSYIPTF and the affinity-enhanced 1G4-*α*95:LY (c259) sequence CAVRPLYGGSYIPTF, which differ at positions 6 and 7 while sharing identical TRAV21*01, TRAJ6*01, TRBV6-5*01, TRBJ2-2*01, and HLA-A*02:01 annotations. In this study, both TRIM candidate generation/scoring and the cellular functional validation assay for NY-ESO-1 used the clinically relevant affinity-enhanced c259 (1G4-*α*95:LY) sequence (CAVRPLYGGSYIPTF).

### 4.2 Model architecture and two-stage training

TRIM tokenizes peptides over a 24-symbol vocabulary comprising the 20 canonical amino acids plus padding, start-of-sequence, end-of-sequence, and unknown tokens. Stage one trains a six-layer causal Transformer decoder (8 heads, embedding dimension 256, maximum sequence length 13, dropout 0.1, no linear bias, no cross-attention) for 20,000 steps (seed 42) to predict the next amino acid autoregressively.

Stage two assembles three components in series:

1. **Shared residue-level TCR encoder**. A pretrained ESM-2 model (`esm2_t33_650M_UR50D`, 33 layers, output dimension 1,280) encodes each available TCR chain (Lin et al., 2023). Special boundary tokens are stripped, the bottom 30 layers remain frozen, the top three layers are fine-tuned, and residue embeddings are linearly projected to a 512-dimensional context space.
2. **Bidirectional interaction bridge**. When both TCR*α* and TCR*β* chains are supplied, an eight-head bidirectional cross-attention block (dropout 0.1) exchanges inter-chain residue context, adds chain-identity segment embeddings, and concatenates the updated sequences into a unified memory bank. A learnable null context vector substitutes when receptor context is absent.
3. **Gated conditional decoder**. The decoder is initialized from the stage-one checkpoint and augmented with gated cross-attention layers inside each of the six Transformer blocks. Each layer’s gate parameter is initialized to zero to preserve the pretrained unconditional peptide distribution at the start of conditional fine-tuning. HLA allele identity is not supplied as a model input in any training or inference path; HLA-binding predictions are applied downstream during candidate filtering where specified.

Stage-two training uses AdamW (*β*_1_ = 0.9, *β*_2_ = 0.95, weight decay 0.1 restricted to parameter tensors of dimensionality ≥ 2, gradient-norm clipping at 1.0) with automatic mixed precision, batch size 32, four gradient accumulation steps, 1,000 linear warmup steps to a base learning rate of 1 × 10^−4^, cosine decay to 1 × 10^−5^, 50,000 total steps, and random seed 42. Module-specific learning-rate scaling applies 1.0× to the interaction bridge and decoder cross-attention layers, 0.1× to the pretrained decoder core, and 0.01× to the unfrozen ESM-2 layers. Anti-collapse regularization combines label smoothing (0.1), entropy regularization (weight 0.01), and inverse-square-root frequency-weighted sampling. For the five-fold NM benchmark, all models were retrained strictly within each fold’s training split with zero exposure to held-out test pairs to eliminate data leakage: each fold independently trained a stage-two conditional generator initialized from the stage-one decoder (seed 42) under both a standard 5,000-step schedule and an extended fold-specific 50,000-step schedule, followed by eight epochs of supervised training for the L1 classification head over that fold’s training positive and negative sets.

### 4.3 Conditioning caliber and checkpoint selection

TRIM supports both paired CDR3 conditioning and full variable-region conditioning (using complete *α* and *β* variable sequences when available, with fallback to CDR3 sequences). For the standardized NM benchmark, which provides CDR3*β*-only inputs, TRIM adopts CDR3 conditioning consistently during both fold-specific training and inference.

Primary computational evaluations used final-step checkpoints (step 50,000 for full conditional training, and step 5,000 or 50,000 for the five-fold benchmark schedules). Across all five benchmark folds under the standard 5,000-step schedule, the validation-loss minimum coincided with the final step.

### 4.4 Generative sampling and likelihood scoring

Standard open-ended generation samples candidate peptide sequences autoregressively per receptor (batch size 250, temperature *T* = 1.2, top-*k* = 20, seed 42), followed by length filtering to retain 8 to 11-mers for downstream analysis.

In the scoring channel, TRIM evaluates candidate peptide *p* under receptor *t* via teacher-forced autoregressive log-likelihood, LL(*p* | *t*) = log *P*(*p* | *t*), forming a training-free L0 score. To remove sequence-length and peptide-prior confounds, length-normalized conditional log-likelihoods are standardized into background *z*-scores against a fixed-seed panel of positive background TCRs (*n* = 16, seed 42), serving as the primary L0 metric. For supervised classification (L1), a lightweight multilayer perceptron head (≈ 0.79M parameters) is trained on top of the conditional generative backbone (and retrained strictly within each fold for the five-fold NM benchmark). Specifically, L1 concatenates four components into a 1,026-dimensional feature vector: (i) a 256-dimensional peptide representation obtained via single-query attention pooling over the final decoder hidden states (masked to non-padding tokens), (ii) a 512-dimensional receptor representation obtained via single-query attention pooling over the interaction-bridge TCR context, (iii) a 256-dimensional elementwise interaction vector formed by multiplying the pooled peptide representation with a linear projection (512 → 256) of the pooled receptor representation, and (iv) two scalar sequence-likelihood features—the length-averaged conditional token log-probability and its difference from the unconditional length-averaged log-probability (unconditional PMI). This vector passes through LayerNorm and two hidden layers (Linear(1026, 512) → GELU → Dropout(0.1) → Linear(512, 256) → GELU → Dropout(0.1) → Linear(256, 1)) to produce a single logit, converted at inference to a binding probability via a sigmoid activation without an additional calibration layer, and evaluated via pooled AUPRC, per-epitope macro AUPRC, pooled AUROC, and macro AUROC.

### 4.5 External comparator protocols

External sequence-discovery and classification methods were evaluated under their official standard protocols:

- **EpitopeGen** (Ma et al., 2026): Evaluated under its official released standard workflow conditioned on CDR3*β* alone. On the NY-ESO-1 1G4/c259 panel (which shares an identical CDR3*β* sequence between parental 1G4 and c259), EpitopeGen was used to assign continuous likelihood-based scores to the 26 tested peptides. For the NM benchmark, likelihood-based scores were evaluated on internal_test.
- **TCRoss / evoTCR** (Yang et al., 2025): Evaluated as a supervised CDR3*β*–peptide physicochemical-interaction Transformer baseline on the NM internal_test split; for the 26-peptide NY-ESO-1 panel, the same pretrained TCRoss discriminator—which also serves as the scoring arm of evoTCR (a TCRoss-guided evolutionary peptide search)—was used to assign continuous scores.

### 4.6 Cellular functional validation of NY-ESO-1 c259 candidates

#### Candidate generation, HLA filtering, and scoring

Candidate NY-ESO-1 variants were generated and scored by TRIM conditioned on the affinity-enhanced 1G4-*α*95:LY (c259) receptor sequence. Generated sequences were filtered for HLA-A*02:01 presentation using NetMHCpan-4.1 (Reynisson et al., 2020), retaining both strong binders and weak binders under default rank thresholds. A panel of 26 variants spanning one to five substitutions relative to SLLMWITQC was selected for HLA-A*02:01 presentability and by their substitutions relative to the native NY-ESO-1 epitope for synthesis and functional testing, and each selected candidate was scored using the TRIM-L1 supervised scoring head on the same conditional generative backbone.

#### Cell lines and lentiviral transduction

The endogenous TCR-*β*-deficient CD8^+^ Jurkat-MA (JMA) cell line (Minervina et al., 2026) was cultured in R10 medium (RPMI 1640, 10% heat-inactivated fetal bovine serum, 1 mM sodium pyruvate, 2 mM L-glutamine, 0.1 mM nonessential amino acids, 50 *µ*M 2-mercaptoethanol, 10 mM HEPES and antibiotics) at 37 °C under 5% CO_2_, maintained near 1 × 10^6^ cells/ml, and passaged every 2 to 3 days. JMA cells (2 × 10^5^ cells/ml in RPMI supplemented with 10% heat-inactivated FBS, Gibco A5669801, and 1% penicillin-streptomycin, Thermo Fisher 15070063) were transduced with lentiviral particles encoding the affinity-enhanced NY-ESO-1-specific 1G4-*α*95:LY (c259) TCR (BPS Bioscience, cat. no. 78676) at a multiplicity of infection (MOI) of 10 in the presence of 8 *µ*g/ml polybrene (Millipore Sigma-Aldrich, TR-1003-G). After 20 minutes at room temperature, cells underwent spinoculation at 800 × *g* for 2 hours at 32 °C, were expanded for 48 hours, selected with puromycin starting on day 3, and sorted for viable TCR-positive cells on a BD FACSMelody cell sorter (BD Biosciences).

#### Receptor expression and signaling verification

Surface expression of CD8, CD3, and TCR*αβ* on transduced and untransduced JMA cells was assessed 48 hours after density-matched passaging using Alexa Fluor 488 anti-CD3 (BioLegend, clone UCHT1, cat. no. 300415), PerCP/Cyanine5.5 anti-CD8 (BioLegend, clone RPA-T8, cat. no. 301032), APC anti-TCR*αβ* (BioLegend, clone IP26, cat. no. 306718; all antibodies diluted 1:400), LIVE/DEAD Fixable Near-IR viability dye (Thermo Fisher L34992, 1:1,000), and Human TruStain FcX (BioLegend 422301, 1:50) at 4 °C, recording at least 10,000 live singlets on a BD FACSymphony flow cytometer. To verify intact peptide-independent TCR-CD3 signaling, 96-well plates were coated with 5 *µ*g/ml anti-CD3 antibody (BioLegend, clone OKT3, cat. no. 317326) for 2 hours at 37 °C, washed with R10, and incubated with transduced or untransduced JMA cells for 18 hours prior to CD69 quantification.

#### Peptides and HLA-A*02:01 antigen-presenting cell preparation

The 26 custom TRIM-generated peptides were synthesized by GenScript Biotech (85% to 98% HPLC purity), reconstituted as purity-corrected stocks, and diluted in R10 medium with final solvent carry-over matched at *≤* 0.03% (v/v) across all wells. MART-1 (`EAAGIGILTV`, BPS Bioscience) served as an irrelevant HLA-A*02:01-binding control peptide alongside native NY-ESO-1 (`SLLMWITQC`). Cryopreserved human PBMCs from an HLA-A*02:01-positive donor (STEMCELL Technologies, cat. no. 70025.1, batch 2607428012; collected under vendor IRB and informed-consent protocols; HLA-A2 status verified by FITC anti-HLA-A2, BioLegend clone BB7.2, cat. no. 343303) were thawed, washed in R10, and depleted of CD3^+^ cells using human CD3 MicroBeads (Miltenyi Biotec, cat. no. 130-050-101; 20 *µ*l per 10^7^ cells for 15 minutes at 4 °C) to minimize allogeneic stimulation; residual CD3^+^ frequencies were verified by flow cytometry.

#### Peptide pulsing, coculture, and flow cytometry readout

CD3-depleted PBMCs (1.0 × 10^6^ cells/ml in R10) were pulsed individually with 10 *µ*M peptide or vehicle control in round-bottom 96-well plates for 2 hours at 37 °C under 5% CO_2_, washed twice, and resuspended at 1.0 × 10^6^ cells/ml. Cocultures combined 1 × 10^5^ pulsed or unpulsed PBMCs with 1 × 10^5^ c259-JMA cells (1:1 effector-to-APC ratio) for 18 hours at 37 °C under 5% CO_2_ across three independent experiments. Each plate included unpulsed PBMCs with c259-JMA cells, soluble anti-CD3 positive controls (5 *µ*g/ml OKT3), c259-JMA alone, and PBMCs alone. After 18 hours, cells were washed and stained for 30 minutes at 4 °C in the dark using the antibody panel above supplemented with BV421 anti-CD69 (BioLegend, clone FN50, cat. no. 310930). At least 20,000 events within the CD8^+^ gate were acquired per sample on a BD FACSymphony using constant voltage settings and compensation beads (Thermo Fisher 01-3333-42). Data were analyzed in FlowJo (v10.0) by sequential gating on FSC-A/SSC-A, FSC-H/FSC-A singlets, viability-dye-negative cells, and CD8^+^CD3^+^TCR*αβ*^+^ responders (using CD8^+^TCR*αβ*^+^ for anti-CD3 controls owing to surface CD3 internalization).

#### Sequence composition and statistical analysis

Tested variants were aligned to native `SLLMWITQC` to tabulate substitution counts, and residue-frequency composition logos for the 15 activating and 11 non-activating peptides (excluding native and MART-1 controls) were generated with WebLogo3 (Crooks et al., 2004). Statistical analyses of cellular activation and classification metrics were performed in GraphPad Prism (v11.1.0). CD69^+^ responder frequencies were evaluated by repeated-measures (RM) one-way ANOVA matched by experimental run with Tukey’s post-hoc comparisons; peptides yielding significantly higher CD69 responses than unpulsed controls were assigned a binary activating label (one label per peptide for all classification and ROC analyses). Continuous TRIM-L1 binding probabilities were evaluated against experimental activation labels via Spearman’s rank correlation (*ρ*) and threshold-independent ROC curve analysis (two-sided *P* against AUROC 0.50), illustrating ranking performance across decision cutoffs. Binary TRIM-L1 classifications at the a priori operating threshold of 0.55 were compared with experimental labels via confusion-matrix metrics and Wilson 95% confidence intervals (Wilson, 1927). For ROC evaluation on the 26-peptide panel (all AUROC values reported in the text and Fig. 5e,f), AUROC 95% confidence intervals and two-sided *z*-tests against AUROC = 0.50 were computed using DeLong’s variance estimator; the Prism ROC summary printed in Fig. 4c (AUROC 0.75, 95% CI 0.53 to 0.96, *P* = 0.036) uses a different CI and *P* -value estimator on the same scores and therefore differs marginally, and within-method score separation was assessed by two-sided Mann–Whitney *U* tests.

## 5 Conclusion

We presented TRIM, a two-stage TCR-conditioned generative framework that decouples natural peptide sequence modeling from paired-chain receptor conditioning and unifies open-space antigen discovery with candidate scoring on a single backbone. Across computational and experimental evaluations, TRIM generates novel multi-substituted NY-ESO-1 agonists confirmed to drive functional CD69 activation in primary HLA-A*02:01 cocultures with c259 responders, and achieves strong leak-free discriminative performance when paired with a lightweight supervised head on the NM benchmark. Together, these findings establish sequence-based conditional generation coupled with calibrated scoring and downstream HLA-binding prioritization as a scalable, experimentally grounded strategy for de novo TCR ligand discovery, providing a foundation for future extensions incorporating explicit HLA conditioning and multimodal candidate refinement.

## Acknowledgments

This study was supported by the National Institute of Allergy and Infectious Diseases of the National Institutes of Health (DP2AI154451 to B.A.). We would like to thank Erik Hooijberg (NKI-AVL, Netherlands) for providing Jurkat-MA cells.

## Author contributions

L.Y. developed TRIM and wrote the paper draft. V.S. performed the experimental validation and contributed to the paper draft. S.M.G., A.C. and S.A. assisted with the experiments and provided logistical support. M.A., B.A. and A.Y. led and supervised the work and edited and prepared the final manuscript.

